# Redesigned TORC1 fluorescent biosensor uncovers Golgi activity

**DOI:** 10.64898/2026.12.03.770984

**Authors:** Qian-yi Zhang, Vincent Pavan, Zhixuan Song, Evan Yu-an Wen, Qingrong Li, Dong Wang, Sohum Mehta, Jin Zhang

## Abstract

The mechanistic target of rapamycin complex 1 (mTORC1) integrates growth factor and nutrient inputs to control anabolic metabolism. Despite its canonical association with lysosomes, mTORC1 and its regulatory components are present at multiple subcellular organelles. The first genetically encoded fluorescent biosensor TORCAR have allowed the detection of subcellular mTORC1 activity, but its low dynamic range limits its use for further dissection of compartmentalized mTORC1 activity. Here we report a next-generation FRET-based mTORC1 activity reporter, TORCAR2, containing a re-engineered molecular switch to enable greater performance. Systematic optimization of the FRET pair, interdomain linkers, and an appended TOR signaling (TOS) motif yielded a 6.6-fold improvement in dynamic range over TORCAR1. TORCAR2 targeted to the lysosome, nucleus, and mitochondria revealed growth factor-stimulated mTORC1 activity at all three compartments, whereas leucine methyl ester (LeuOMe) induced spatially restricted responses. Furthermore, both platelet-derived growth factor (PDGF) and LeuOMe induced robust mTORC1 activity at the Golgi, where mTORC1 dynamics has not been previously measured. Our findings further resolve the compartmentalized architecture of mTORC1 signaling, provide the first real-time measurement of mTORC1 activity at the Golgi, and establish TORCAR2 as a tool for mapping mTORC1 activity architecture in physiology and disease.

## Introduction

The mechanistic target of rapamycin complex 1 (mTORC1) is a conserved serine/threonine kinase that functions as the master regulator of cellular metabolism by sensing nutrient signals to promote anabolic processes^1,2^. mTORC1 comprises mTOR, Raptor (regulatory associated protein of mTOR), mLST8 (mammalian lethal with SEC13 protein 8), DEPTOR (DEP-domain-containing mTOR-interacting protein), and PRAS40 (40 kDa proline-rich Akt substrate)^3^. Raptor is the complex-defining subunit that distinguishes mTORC1 from mTORC2 and allows mTORC1 to recognize specific substrates containing the TOR signaling (TOS) motif^4^. mTORC1 integrates various signals such as growth factors and amino acids. Growth factor signals relayed through the PI3K-Akt pathway lead to Akt-mediated phosphorylation of lysosomal TSC2, suppressing TSC GTPase-activating protein (GAP) activity toward Rheb GTPase and allowing GTP-bound Rheb to allosterically activate mTORC1^5–7^. Alternatively, nutrients such as amino acids induce mTORC1 activation via heterodimeric Rag GTPases, which bind Raptor and recruit mTORC1 to the lysosomal surface for activation by Rheb^8–10^.

Both growth factor and amino acid signaling converge at the lysosome, which is considered the principal signaling hub for mTORC1^1^^1^. Once activated, mTORC1 then phosphorylates a variety of downstream targets that control protein, lipid, and nucleotide biosynthesis^2^. However, the diverse locations of mTORC1 targets suggest that mTORC1 is likely active at various other subcellular locations to achieve optimal regulation of cell signaling and homeostasis. Master kinases are known to employ compartmentalized signaling to ensure targeting specificity and efficiency in response to diverse stimuli, and mTORC1 components have been found at multiple locations beyond the lysosome, such as the nucleus^1^^2^, Golgi^1^^3^, mitochondria^1^^4^, and peroxisomes^1^^5^. However, the mechanism and functions of the spatial regulation of mTORC1 are incompletely understood. It is therefore crucial to illuminate the activity architecture of mTORC1 signaling to uncover new functions of mTORC1 and gain insights into pathological mechanisms.

Förster resonance energy transfer (FRET) based genetically encoded kinase activity reporters (KARs) allow for the dissection of compartmentalized of kinase activity in living cells^1^^6,17^. KARs typically consists of a kinase sensing unit and fluorescent reporting unit. The sensing unit detects kinase activity and undergoes an intramolecular conformational change that promote detectable fluorescence changes in the reporting unit^18^. We previously constructed a genetically encoded mTORC1 activity reporter (TORCAR) by sandwiching the full-length mTORC1 substrate 4EBP1 between the fluorescent proteins (FPs) Cerulean and YPet^19^. Phosphorylation of the TORCAR 4E-BP1 domain by mTORC1 drives a conformational change that alters FRET between the two fluorophores. TORCAR has since become an invaluable tool for studying compartmentalized mTORC1 signaling^20–23^, but its modest dynamic range limits broader applications to illuminate subtle, physiological mTORC1 signaling, underscoring the need for improved sensors. Further engineering, however, is constrained by the current sensor architecture: full-length 4E-BP1 is intrinsically disordered and undergoes only a limited phosphorylation-induced conformational change, thus restricting dynamic range, while also offering few discrete handles for optimization^24^.

Here, we address these challenges by re-architecting TORCAR around a more modular sensing unit design typical of most KARs, in which a kinase specific-substrate peptide is paired with a phosphoamino acid binding domain (PAABD)^16^. In this design, phosphorylation of the substrate induces binding by the PAABD, bringing the two FPs flanking the sensing domain in closer proximity and producing a change in FRET. Through systematic optimization of the substrate, FRET pair, linkers, and docking motifs, we succeeded in generating a next-generation mTORC1 activity reporter, TORCAR2. TORCAR2 shows a 6.6-fold improvement in dynamic range over TORCAR1 while retaining robust selectivity for mTORC1. When targeted to different subcellular locations including the lysosome, nucleus, Golgi, and mitochondria, TORCAR2 revealed distinct mTORC1 activity dynamics in response to growth factor and amino acid stimulation and resolved a previously unrecognized pool of mTORC1 activity at the Golgi.

## Results

### Rational engineering of a mTORC1 sensor with enhanced sensitivity

To build a modular mTORC1-sensitive molecular switch, we began by seeking a mTORC1 substrate peptide that, combined with a compatible PAABD and cyan-yellow FRET pair, would yield a phosphorylation-dependent emission ratio change in response to mTORC1 activity (**Fig 1a**). ULK1 is a well-known target of mTORC1, which gets phosphorylated by mTORC1 at Ser758 to inhibit autophagy in nutrient-rich conditions^25,26^. Because mTOR is a proline-directed Ser/Thr kinase^27,28^, we selected the Pin1 WW domain, commonly used in other KARs to recognize phosphorylated Ser/Thr-Pro peptides^29^, as the PAABD. We therefore tested a 22-residue peptide sequence spanning ULK1 SerS758 and incorporated it into a WW domain containing kinase activity reporter backbone that uses ECFP and Ypet as the FRET pair, as well as a 116 amino acid flexible Eevee (EV) linker separating the WW domain and the substrate (**Fig 1b**). Serum- and amino acid-starved NIH3T3 cells expressing this initial prototype (TORCAR1.1) showed a modest yellow-over-cyan (Y/C) emission ratio change (maximum ratio change [ΔR/R] = 5.4 ± 0.4%; mean ± SEM, n = 104 cells) upon stimulation with platelet-derived growth factor (PDGF) to induce mTORC1 activity. Considering that our ULK1-derived peptide contains multiple Ser and Thr residues, we sought to ensure that sensor responses would only arise from phosphorylation at Ser758, rather than at surrounding sites, by mutating all other potential phospho-acceptors to alanine. The resulting variant (TORCAR1.2) not only retained a PDGF-induced emission ratio response in double-started NIH3T3 cells but also showed slightly improved performance ([ΔR/R] = 8.7 ± 0.5%, n = 82 cells vs. 5.4 ± 0.4%, n = 104 cells, P = 1.6 × 10⁻⁷, t test) compared to the native ULK1 peptide (**Fig 1b, Supp Fig 1a**).

**Figure 1.**
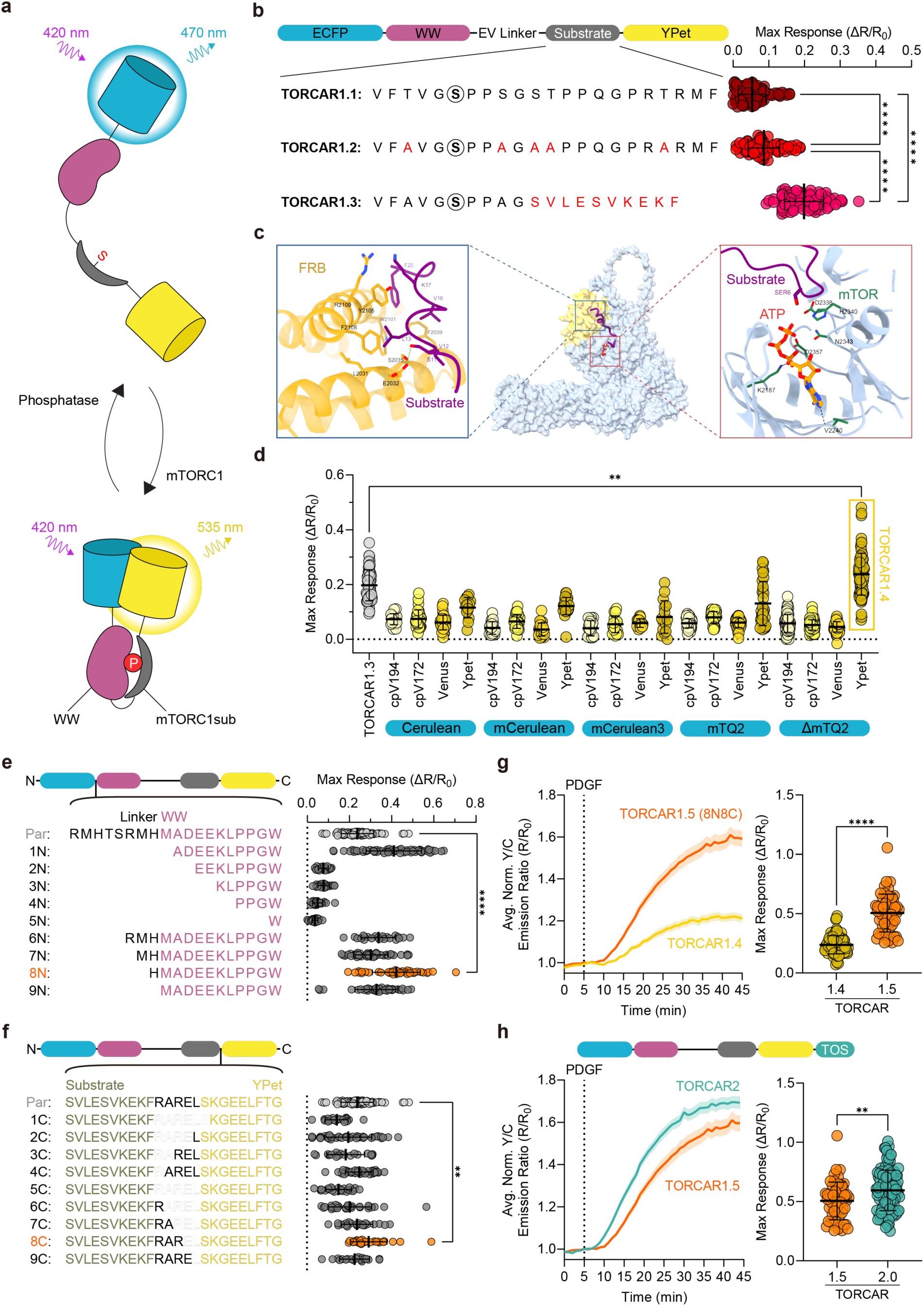
Rational engineering of a mTORC1 sensor with enhanced sensitivity. **a.** Illustration of TORCAR2 mode of action. **b.** Engineering an mTORC1-specific substrate. Top, domain organization of the TORCAR1.x reporters. Bottom left, substrate sequences of the three variants; the phosphoacceptor serine corresponding to human ULK1 Ser758 is circled, and residues altered between variants are highlighted in red. Right, maximum response (ΔR/R₀) to PDGF (50 ng/mL) in serum-starved NIH3T3 cells; (n =104, 82 and 54 cells from N>3 independent experiments). **c.** Alpha Fold modeling of engineered substrate with a truncated mTOR (middle). Insets show engineered substrate positioned towards the mTOR catalytic cleft (left), and engineered substrate interacting with the FRB domain (right). **d.** Screen of donor–acceptor fluorescent protein pairs. Maximum PDGF-stimulated responses (ΔR/R₀) in serum-starved NIH3T3 cells; each symbol represents one cell (n = 83–14 cells from N>3 independent experiments each). **e** and **f.** Optimization of junctions between (**e**) mTurquoise2Δ and the WW domain or (**f**) the substrate peptide and YPet. Left, schematic highlighting the modified junctions, which specific variants detailed below. Right, maximum response (ΔR/R₀) to PDGF (50 ng/mL) in double-starved NIH3T3 cells (**e:** n = 83–23 cells, **f:** n = 83–19 cells; N ≥ 3 independent experiments per variant)**. g.** (Left) Representative time courses of TORCAR 1.5 (n=16 cells) and TORCAR 1.4 (n=12 cells) responses in PDGF-treated NIH3T3 cells. (Right) Maximum PDGF-stimulated of TORCAR 1.5 (n=55 cells) and TORCAR 1.4 (n=83 cells) responses. **h.** (Top) Schematic of TORCAR2, highlighting addition of a C-terminal TOS motif. (Left) Representative time courses of TORCAR2 (n=29 cells) and TORCAR 1.5 (n=16 cells) responses in PDGF-treated NIH3T3 cells. (Right) Maximum PDGF-stimulated TORCAR2 (n=112 cells) and TORCAR1.5 (n=55 cells). Time courses are representative of 3 independent experiments unless specified. Data are mean ± SEM from three independent experiments. Dashed lines indicate compound additions. Data were analyzed using multiple unpaired, two-sided Student’s t-tests (**d-h**). ns, P > 0.05; *P ≤ 0.05; **P ≤ 0.01; ***P ≤ 0.001; **P ≤ 0.0001.

mTORC1 is known to direct substrates towards its catalytic cleft using a docking site located within the FRB domain^30^. S6 kinase beta-1 (S6K1) contains a short amphipathic helix that binds this surface, and mutating Leu396, which inserts into the FRB pocket, was shown to reduce phosphorylation of S6K1-Thr389 by mTORC1^30^. We therefore hypothesized that modifying the C-terminus of our substrate peptide to incorporate the FRB-interacting amphipathic helix from S6K1 would further enhance TORCAR 1.2 performance. Supporting our hypothesis, AlphaFold 3 modeling of this hybrid substrate complexed with mTOR (residues 766–2549) and ATP suggested a two-site binding mode in which FRB recruitment successfully positions Ser758 for phosphorylation (**Fig 1c)**. Specifically, the top-ranked model showed the S6K1-derived segment of the substrate packed against the FRB domain at the previously identified site^30^, with Leu13 – corresponding to S6K1 Leu396 – inserted into a hydrophobic pocket of the FRB domain (**Fig. 1c**). From this FRB-bound position, the peptide extends into the catalytic cleft, placing the phospho-acceptor Ser758 near the mTOR catalytic loop and the bound ATP (**Fig. 1c**). AlphaFold3 modeling also predicted good binding of the phosphorylated substrate (p-Ser758) with the Pin1 WW domain (residues 1–54) (**Supp Fig. 1b**). Consistent with these predictions, a sensor variant containing this hybrid substrate, TORCAR 1.3, showed an over 2-fold higher PDGF-stimulated response in NIH3T3 cells versus TORCAR1.2 ([ΔR/R] = 19.7 ± 0.7%, n = 54 cells vs. 8.7 ± 0.5%, n = 82 cells, P<0.0001, t test) (**Fig 1b**). PDGF induced TORCAR 1.3 response was abolished by pretreatment with the mTOR inhibitor Torin1 (**Supp Fig 1c**), confirming that the sensor containing this engineered substrate specifically reports mTOR activity.

Having obtained a robustly performing mTORC1-specific substrate, we then turned to the sensor backbone, comprising the FP pair, EV linker, and interdomain junctions. We began by screening multiple CFP and YFP pairs in the TORCAR1.3 background to identify an optimal FRET pair. We test five different bright CFPs (mTurquoise2Δ, mTurquoise2, Cerulean, mCerulean3, and mCerulean), all previous used in FRET-based biosensors, in combination with 4 different YFPs (cpVenus172, Ypet, cpVenus194, and mVenus)^31^. Of the 20 combinations tested, the mTurquoise2Δ/YPet pair showed the best response ([ΔR/R] = 23.7% ± 0.7%, n = 83 cells), which was significantly improved compared with TORCAR1.3 (P=1.2 × 10⁻^3^) (**Fig 1d**). Next, we attempted to optimize the length of the flexible EV linker connecting the substrate and the WW domain, as increasing the separation between the substrate peptide and PAABD has previously shown to improve sensor performance reducing the basal FRET in the unphosphorylated state^32^. However, among TORCAR variants incorporating EV linkers ranging in length from 20 to 314 amino acids, the original 116 aa EV already present in TORCAR 1.3 showed the highest PDGF-stimulated Y/C ratio change (**Supp Fig1d**) and was thus retained. This sensor was designated TORCAR1.4 and used as the basis for subsequent optimization.

Modifying the junction sequences connecting the sensing unit and reporting unit components has also been shown to dramatically alter the performance of FRET-based sensors, likely by altering the relative orientation and positioning of the fluorophores for more favorable energy transfer in the phosphorylated state^33,34^. In TORCAR1.4, the donor ΔmTurquoise2 is joined to the WW domain by an eight-residue junction, RMHTSRMH (**Fig 1e**). We systematically shortened this region, working outward in both directions from the junction into the flanking domains. We first removed the entire junction and then truncated progressively into the N terminus of the WW domain (1N–5N, removing up to ten residues) (**Fig 1e**). Sensor response declined sharply as soon as truncation reached the WW domain and decreased further with each additional residue removed, indicating that the structural integrity of the WW domain is required for sensor performance. Notably, removal of the entire junction together with the initiating methionine of the WW domain (1N) increased the dynamic range relative to parental TORCAR1.4 (**Fig 1e**), indicating that a more rigid confirmation in this junction favors sensor performance. We therefore focused on the RMH motif, which occurs twice in the parental junction. A single RMH repeat (6N) likewise increased the dynamic range relative to TORCAR1.4, so we truncated this motif one residue at a time from both ends, generating MH (7N), H (8N), and no junction (9N) (**Fig 1e**), as well as R (10N), RM (11N), and M (12N) (**Supp Fig 1e**). Because removal of the initiating methionine did not compromise the performance of 1N, we tested the same junction series in a WW domain lacking that methionine (13N–17N). Finally, we truncated the C-terminal tail of ΔmTurquoise2 by one and two residues (18N, 19N) (**Supp Fig 1e**).We ultimately identified two variants, 1N, which lacks the entire original linker and initial methionine of the WW domain, and 8N, in which of the original junction is reduced a single histidine, that showed equally strong enhancement of PDGF-stimulated responses ([ΔR/R] =41.0± 1.7 and 42.2± 1.8%, and n = 62 and n= 39 cells, respectively; P=0.64) compared with TORCAR 1.4 ([ΔR/R] = 23.7± 1.6%, n =83 cells) (**Fig. 1e** and **Supp Fig 1e**). Of these two, we carried forward the 8N construct because it showed a lower basal emission ratio ([R] = 2.0 ± 0.1) than 1N ([R] = 3.1 ± 0.1), which was comparable to that of TORCAR 1.4 ([R] = 2.4 ± 0.1) (**Supp Fig 1e**). We then repeated this strategy with the C-terminal junction of TORCAR 1.4, which connects the mTORC1 substrate to YPet through a five-residue sequence, RAREL. Truncating one residue at a time from either end identified construct 8C, in which the junction is shortened to RAR, as the best-performing variant ([ΔR/R] = 29.8± 1.9%, n = 27 cells; P = 2 × 10⁻^3^ vs. TORCAR1.4) (**Fig. 1f**). Incorporating the optimized N- and C-terminal junctions (8N and 8C) into a single construct yielded TORCAR1.5 ([ΔR/R] = 50.5 ± 2.1%, n = 55 cells) (**Fig. 1g**), which showed and even greater enhancement versus TORCAR1.4 (P < 0.0001, t-test) (**Supp Fig. 1f)**.

Finally, we tested whether including a TOR signaling (TOS) motif, a conserved mTORC1 docking sequence found in well-studied endogenous substrates such as 4E-BP1 and S6K1^35^, would further boost TORCAR performance. We therefore modified TORCAR1.5 to incorporate the TOS motif from 4E-BP1 (FEMDI) at the C-terminus of YPet, placing it adjacent to the substrate peptide attached to the YPet N-terminus without altering the overall sensor architecture. Although the TOS motif binds Raptor, at a site distal to the catalytic cleft, we reasoned that the presence of a TOS motif would promote TORCAR recognition and recruitment by mTORC1, leading to an improved response. Indeed, the resulting construct showed an even higher PDGF-induced response than TORCAR 1.5 (59.5 ± 1.6%, n = 112 cells,; P = 0.0014, t test) (**Fid 1h**). We designated this final construct TORCAR2.

### Characterizing TORCAR2 performance and specificity

Compared with original TORCAR ([ΔR/R] = 9.0 ± 0.7%, n = 38 cells), TORCAR2 showed an approximately 6.6-fold improvement in dynamic range ([ΔR/R] = 59.5 ± 1.6% n = 112 cells; P <0.001, t-test) upon PDGF stimulation in double-starved NIH3T3 cells (**Fig. 2a, 2b**). This response was abolished in cells expressing a negative-control sensor in which the sole phosphoacceptor serine was substituted with alanine (TORCAR2 S/A) (**Fig. 2c, 2d**), confirming that the FRET response is indeed dependent on phosphorylation at this site. Importantly, after PDGF-induced TORCAR2 response reached a plateau, the yellow over cyan emission ratio quickly decreased following acute addition of the mTOR inhibitor Torin 1, returning to near-baseline levels, demonstrating the reversibility of the biosensor. Notably, TORCAR2 emission ratio changes showed strong agreement with the dynamics of PDGF- and Torin 1-induced changes in endogenous ULK1 Ser758 phosphorylation (**Fig. 2e, Supp Fig. 2a**), indicating that TORCAR2 recapitulates endogenous substrate phosphorylation for tracking of mTORC1 activity dynamics.

**Figure 2.**
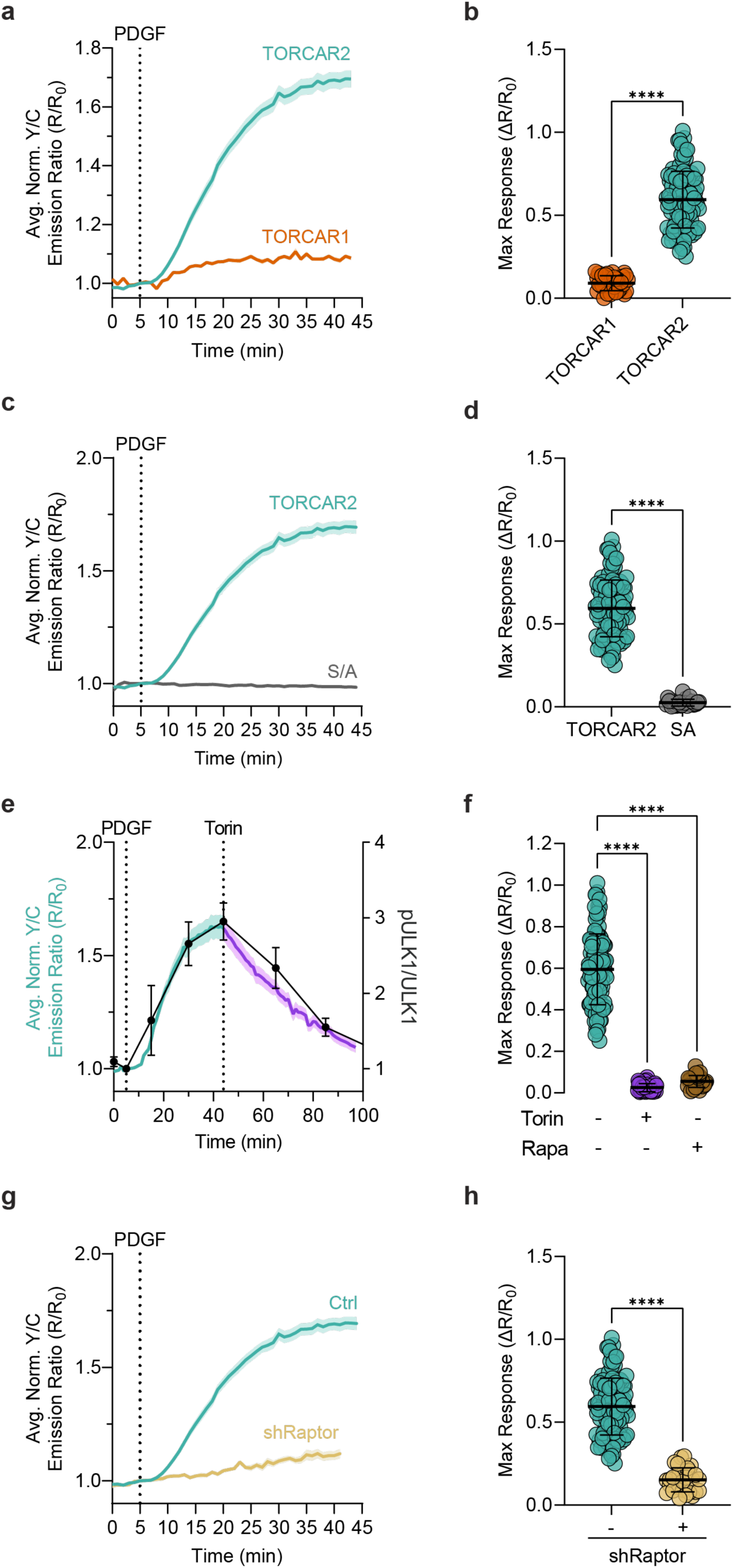
Characterization of TORCAR2 performance and specificity. **a.** Representative time courses of TORCAR2 (n= 29 cells) and TORCAR1 (n = 12 cells) in response to PDGF (50 ng/mL). **b.** Maximum responses of TORCAR2 (n = 122) or TORCAR1 (n = 38) in NIH3T3 cells in response to PDGF (50ng/mL). **c-d.** Representative time courses of WT TORCAR2 (n=29 cells) and its phosphorylation-deficient S/A variant (n=7 cells) in response to PDGF (50 ng/mL). **e.** Time course of TORCAR2 response and endogenous ULK1 phosphorylation under matched conditions. Double-starved NIH3T3 cells were treated with PDGF (50 ng/mL) for 45 min, followed by Torin1 (1 μM). Right axis, TORCAR2 emission ratio change (n= 14 cells). Left axis, pULK1 (Ser758)/total ULK1 quantified by immunoblotting of cells under the same treatment, normalized to timepoint 0. **f**. Maximum TORCAR2 response (ΔR/R₀) in NIH3T3 cells pretreated with vehicle (n = 112), Torin 1 (1 μM; n=44) or rapamycin (1 μM; n=41) for 60min min and then stimulated with PDGF (50 ng/mL) in the continued presence of inhibitor. **g.** Representative time courses of TORCAR2 in WT (n = 29) or shRaptor NIH3T3 cells (n = 5) in response to PDGF (50ng/mL). **h.** Maximum responses of TORCAR2 in WT (n = 112) or shRaptor NIH3T3 cells (n = 28) in response to PDGF. Time courses are representative of 3 independent experiments; maximum response is pooled from 3 independent experiments. Data are mean ± SEM from three independent experiments. Dashed lines indicate compound additions. Data were analyzed using multiple unpaired, two-sided Student’s t-tests (**b, d, f, h**). Significance symbols denote ns, P > 0.05; *P ≤ 0.05; **P ≤ 0.01; ***P ≤ 0.001; **P ≤ 0.0001.

Next, we validated TORCAR2 selectivity for mTORC1 over mTORC2 using three independent perturbations. First, we pretreated cells with Torin 1, an ATP-competitive inhibitor that binds the mTOR catalytic site and therefore inhibits both mTORC1 and mTORC2^36^. Consistent with our acute inhibition experiments, Torin 1 pretreatment completely abolished the PDGF-induced TORCAR2 emission ratio change (**Fig. 2f, Supp Fig 2b**), indicating that the response is fully dependent on mTOR activity. However, because Torin 1 does not distinguish between the two mTOR complexes, we next sought to assess mTORC1 selectivity using rapamycin, an allosteric inhibitor that acts through FKBP12 at the FRB domain and preferentially inhibits mTORC1^37^. Given our sensor’s design, the S6K1-derived FRB docking sequence is expected to directly compete with the FKBP12-rapamycin complex for access to the rapamycin-binding surface on the FRB domain, and indeed, pretreating NIH3T3 cells with rapamycin strongly inhibited the PDGF-induced TORCAR2 response (**Fig. 2f, Supp Fig 2c**). Finally, we turned our attention to the complex-defining subunit Raptor, which distinguishes mTORC1 from Rictor-containing mTORC2^38,39^. RNAi-mediated knockdown of Raptor was shown to reduce mTORC1 signaling^40^ without impairing mTORC2 function, whose assembly and signaling are Raptor independent^41^. Thus, we tested TORCAR2 responses in NIH3T3 cells where Raptor expression was knocked down via stable expression of short hairpin RNAs (shRaptor)^42^ (**Supp Fig 2d**). When expressed in shRaptor NIH3T3 cells, TORCAR2 showed significantly decreased PDGF-induced responses ([ΔR/R] = 15.2 ± 1.4% n = 28 cells) compared to WT cells (P <0.001, t-test), confirming that TORCAR2 robustly and selectively reports mTORC1 activity (**Fig 2g, 2h**). The residual response is consistent with incomplete and variable Raptor depletion across the cell population (**Supp Fig 2d**) since Torin 1 and Rapamycin both strongly abolished the PDGF-induced response in control cells (**Fig. 2c**). TORCAR2 basal emission ratios were similarly reduced in Raptor-depleted cells (WT: [R] = 2.12 ± 0.03, n = 112 cells, vs. shRaptor: [R] 1.96 ± 0.05, n = 28 cells; P = 0.007) (**Supp Fig. 2e**), indicating that TORCAR2 detects basal mTORC1 activity in resting cells as well as the response to acute stimulation. Together, these results establish TORCAR2 as a robust and selective tool for visualizing mTORC1 activity dynamics.

### Subcellular mTORC1 activity dynamics captured by TORCAR2

At the lysosome, mTORC1 senses amino acid sufficiency through the Rag GTPases^9,10^, and growth factor through dissociation of the inhibitory TSC complex^43^. Besides these canonical roles, mTORC1 activity has also been reported at several other subcellular compartments. In the nucleus, for example, growth factor–stimulated mTORC1 was found to require nuclear Akt and a nuclear pool of active Rheb^21,22^. Nuclear mTORC1 activity has been linked to transcriptional outputs distinct from those of the lysosomal pool^23^. Mitochondrial mTOR activity was also noted two decades ago^14,44^, and we previously observed that mitochondrial TORCAR responses persisted when following selective blockade of the lysosomal pool using Lyso-TerminaTOR, a genetically encoded mTORC1 inhibitor, highlighting a distinct pool of mitochondrial mTORC1^23^. However, mTORC1 activity dynamics have not been systematically examined under both growth factor and amino acid stimulation conditions. Because these two signals engage mTORC1 through distinct regulatory mechanisms, comparing these inputs may reveal differences in the regulation of compartmentalized mTORC1 activity. We therefore stimulated cells with platelet-derived growth factor (PDGF) or leucine methyl ester (LeuOMe) to probe growth factor- and amino acid-dependent mTORC1 signaling, respectively, and used TORCAR2 to compare mTORC1 activity across subcellular compartments in living cells.

To visualize dynamic mTORC1 activity at each compartment, we targeted TORCAR2 to the lysosomal surface by fusion to LAMP1^19^, the nucleus by 3 tandem repeats of the nuclear localization signal (NLS)^45^, and the outer mitochondrial membrane by the DAKAP1 targeting sequence^46^ (**Fig. 3a**). Each construct showed the expected localization, with Lyso-TORCAR2 colocalizing with LysoTracker, Nuc-TORCAR2 with the nucleic acid stain SYTO 59, and Mito-TORCAR2 with MitoTracker (**Fig. 3a**). For every targeted sensor we generated the corresponding nonphosphorylatable S/A mutant as a control.

**Figure 3.**
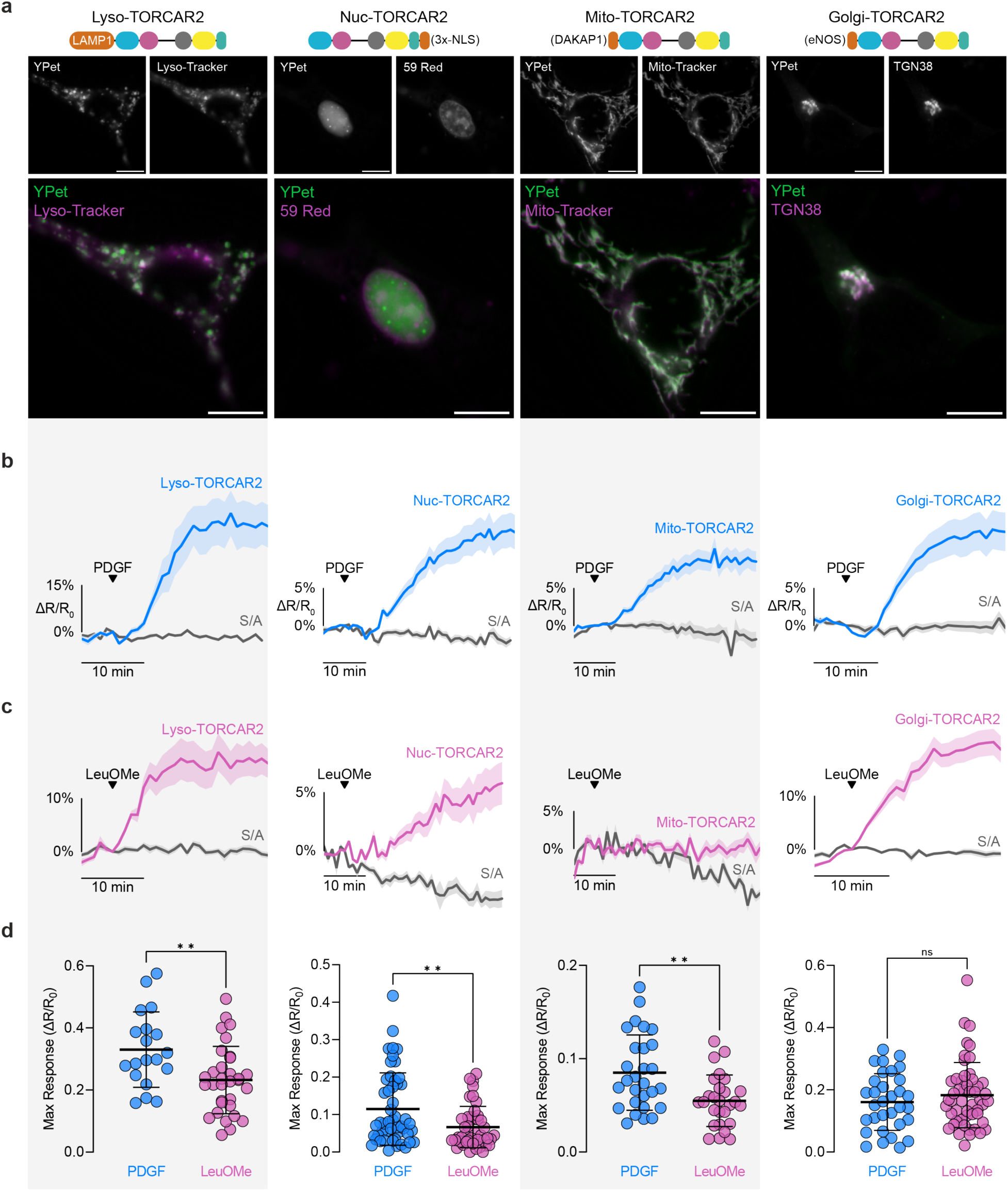
Subcellular mTORC1 signaling illuminated by TORCAR2. **a.** (Top) Illustration of targeted sensor design, and (bottom) representative fluorescence images of TORCAR2 targeted to the lysosome, nucleus, mitochondria, and Golgi. **b–c**, Time courses after PDGF (50 ng/mL; **b**) or LeuOMe (7.5 mM; **c**) stimulation in NIH3T3 cells expressing subcellular TORCAR2 constructs. **d.** Maximum response of targeted TORCAR2, comparing the two stimuli within each location. Time courses are representative of 3 independent experiments; maximum response is pooled from 3 independent experiments. Data are mean ± SEM from three independent experiments. Dashed lines indicate compound additions. Data were analyzed using multiple unpaired, two-sided Student’s t-tests (**d**). Significance symbols denote ns, P > 0.05; *P ≤ 0.05; **P ≤ 0.01; ***P ≤ 0.001; **P ≤ 0.0001.

In double starved NIH3T3 cells, Lyso-TORCAR2 reported a robust PDGF-induced response (Lyso-TORCAR2 = 33 ± 2.8%, n =19) (**Fig 3b**), consistent with previously reported growth factor-stimulated mTORC1 activation by lysosomal GTP-bound Rheb (24529379). The SA mutant of the sensor did not respond, indicating that the response comes from the phosphorylation of the substrate (**Fig 3b**). LeuOMe also elicited a robust response from Lyso-TORCAR2 ([ΔR/R] = 23.2 ± 1.9%, n = 32 cells) that was smaller than that of PDGF (P=0.0044, t test). We then asked whether TORCAR2 could resolve activity at the non-canonical compartments. In the nucleus, PDGF induced a 12.1 ± 1.4% (n = 47 cells) response, whereas LeuOMe produced a smaller one (6.7 ± 0.8%, n = 44 cells; P=0.0044, t test) (**Fig. 3c, d**), indicating that nuclear mTORC1 is activated more effectively by growth factor than by amino acid input. At mitochondria, PDGF elicited the smallest response of the other compartments (8.5 ± 0.8%, n = 28 cells) (**Fig. 3b, d**), whereas LeuOMe produced no response distinguishable from the S/A control (**Fig. 3c**). The mitochondrial pool of mTORC1 thus appears to be engaged by growth factor signaling but not effectively activated by the leucine signal under these conditions.

The Golgi apparatus, an organelle traditionally devoted to protein trafficking, has emerged as a key signaling hub^47,48^, and more recently as a potential site of mTORC1 signaling^49^. mTOR contains a localization signal that promotes Golgi targeting^13,50^, and Golgi-resident proteins GRASP55 and SCYL1 were recently identified as mTORC1 substrates^51,52^. On the other hand, Golgi-localized Rheb was shown to activate lysosomal mTORC1 at Golgi–lysosome contact sites, whose abundance increases with amino acid supply^53^. Thus, it is not clear whether mTORC1 is active in the Golgi compartment or Golgi localized pathway components are just contributors and/or consequences of Golgi–lysosome crosstalk. To directly answer this question, we targeted TORCAR2 to the Golgi membrane by incorporating the N-terminal targeting sequence of endothelial nitric oxide synthase (eNOS)^54^. The fluorescence of Golgi-TORCAR2 was localized to a perinuclear region, colocalizing with mCherry-tagged Golgi resident protein GalT. In double-starved NIH3T3 cells, Golgi-TORCAR2 showed a strong PDGF-induced response (16.1 ± 1.6%, n = 32 cells), revealing dynamic mTORC1 activity at the Golgi. Interestingly, while LeuOMe is consistently a weaker activator of mTORC1 compared to PDGF at the lysosome, nucleus and mitochondria, the Golgi pool of mTORC1, by contrast, responded to both PDGF and LeuOMe (18.3 ± 1.5%, n = 51 cells) with equal amplitude (P=0.32), with no response from the S/A mutant (**Fig. 3b, c, d**). The strong LeuOMe mTORC1 activity detected at the Golgi corroborates a previous report showing that Golgi-localized proton-assisted amino-acid transporter 4 (PAT4) was associated with a pool of mTORC1 and its regulator Rab1A in colorectal cancer^55^ and indicates Golgi is a strong hub for amino-acid induced mTORC1 activity.

## Discussion

The engineering of TORCAR2 demonstrates that a modular mTORC1 sensing unit supports high dynamic range sensor design. The redesigned mTORC1 sensing domain allowed for systematic optimization of each of the modules, including the substrate, flexible linkers, FRET pairs, and interdomain linkers, which led to significantly increased dynamic range. Notably, we found that the residue composition rather than the length of the interdomain inkers was the most critical for sensor performance. Our junction screen points to a design principle analogous to the engineering of single-fluorophore biosensors, where the gatepost residues connecting the sensing and reporting domains strongly influence the chromophore environment and are a primary target of optimization. In the CFP/YFP-FRET architecture here, a small number of residues at the interface between the sensing and reporting units governs performance by potentially influencing the fluorophore orientation for efficient FRET. Future work for engineering FRET-based biosensors may consider systematic mutagenesis and screening for maximum dynamic range. More broadly, the modular sensing domain opens the door to future mTORC1 sensors adopting different reporting architectures, including single-fluorophore designs, and allowing mTORC1 activity visualization in a wider range of physiologically relevant contexts. Given that TORCAR2 contains mTurquoise2Δ, an FP whose long, mono-exponential fluorescence lifetime decay is well suited for fluorescence-lifetime imaging microscopy (FLIM), TORCAR2 may be directly compatible with lifetime-based imaging applications in complex physiological samples such as tissue and in vivo preparations.

mTORC1 signaling is often viewed as a lysosome-centered pathway, where nutrient availability promotes its activation and subsequent regulation of anabolic processes. However, the distribution of mTORC1 substrates throughout the cell raises the possibility that its signaling extends beyond this canonical site of activation, and a lysosome-centric model does not fully answer how mTORC1 is able to carry out its diverse functions to maintain cellular homeostasis. Cells widely employ compartmentalization to ensure efficient and specific signaling, and our data show that mTORC1 is no exception. Our findings align with previous findings of mTORC1 upstream regulators and downstream effectors being present in other subcellular locations such as the nucleus, Golgi, and mitochondria. We further show that mTORC1 activity in each of these compartments is distinctly regulated. While PDGF induced mTORC1 activity at all four compartments, LeuOMe-induced mTORC1 activity was strongest at the lysosome and Golgi. Indeed, mTORC1 responses at the Golgi were particularly striking, indicating equally rapid and robust increases to both growth factor and nutrient signaling. Previous evidence of local mTORC1 activity at the Golgi is indirect. However, targeting TORCAR2 to the Golgi allowed us to show for the first time the dynamic activity of mTORC1 activity at the Golgi that responds to growth factor and amino acid. More work is to be done on the specific regulation and functions of mTORC1 activity at the Golgi compartment.

In summary, the redesigned mTORC1 sensing domain featured in TORCAR2 represents the next generation of mTORC1 activity reporters. We demonstrate one of its applications here by systematically optimizing a CY-FRET based TORCAR2, which has a significantly improved dynamic range that allowed for the illumination of distinct subcellular mTORC1 activity profiles in response to diverse stimuli. TORCAR2 revealed the Golgi as a robust mTORC1 signaling hub, underlying TORCAR2’s ability to advance our understanding of mechanisms underlying compartmentalized mTORC1 signaling.

## Methods

### Reagents and drug treatment

PDGF (P3201) was purchased from Sigma and was used at 50 ng ml−1 to stimulate starved cells. MitoTracker red (M22425) and LysoTracker green (L7526) were purchased from Thermo Fisher Scientific and used at 100 nM final concentration. Torin 1 was purchased from TOCRIS (4247) and used at 1 μM for a 30-min pretreatment before imaging experiments were performed.

### Constructs and cloning

TORCAR1 was described previously^19^. TORCAR1.1, TORCAR1.2 and TORCAR1.3 were generated by PCR amplification of the EV linker–YPet from EKAR4^29^ using forward primers encoding a KpnI site followed by the substrate sequence for the corresponding variant and a reverse primer encoding an EcoRI site. Flanking bases were included to permit efficient digestion of amplicons with KpnI and EcoRI (Thermo Scientific), which were ligated into KpnI/EcoRI-digested EKAR4 backbone. FRET pair variants of TORCAR1.3 were then generated in two steps. First, unique SpeI and SacI sites were introduced immediately downstream of ECFP and upstream of the YPet, respectively, in TORCAR1.3, via Gibson assembly using the NEBuilder HiFi DNA Assembly Kit (New England Biolabs). Fragments encoding each CFP variant were then PCR amplified using forwards primers encoding a 6-bp 5’ extension, NheI site, and a start codon and reverse primers encoding a SpeI site and 6-bp 3’ extension. Fragments encoding each YFP variant were similarly amplified to incorporate a 6-bp 5’ extension and SacI site and a stop codon, EcoRI site, and 6-bp 3′ extension. NheI/SpeI-digested (Thermo Scientific) CFP fragments and SacI/EcoRI-digested (Thermo Scientific) YFP fragments were then ligated into TORCAR1.3 backbone digested with the corresponding enzyme pair to obtain the desired combinations. For EV linker-length screening, KpnI/Kpn2I-digested (Thermo Scientific) fragments encoding EV linkers of varying lengths (EV40, EV116, EV220, and EV314)^32^ were ligated into KpnI/Kpn2I-digested TORCAR1.4 backbone. N-terminal and C-terminal linker variants of TORCAR1.4 were generated by Gibson assembly using the NEBuilder HiFi DNA Assembly Kit (New England Biolabs). For N-terminal truncations, the TORCAR1.4 WW domain was PCR amplified using forwards primers encoding the respective linker sequences. For C-terminal truncations, fragments each encoding one linker variant were amplified from TORCAR1.4 Ypet. To incorporate a TOS motif at the C terminus of TORCAR1.5, YPet was PCR amplified using forward and reverse primers encoding a 6-bp 5’ extension, Kpn2I site and a short flexible linker followed by the TOS motif (FEMDI), stop codon, EcoRI site and 6-bp 3’ extension, respectively. The Kpn2I/EcoRI-digested fragment was ligated into TORCAR1.5 backbone digested with the same enzymes. TORCAR2 S/A mutants were constructed similarly, using forward primers encoding a Ser>Ala substitution in the substrate, along with a Kpn2I site and 6 bp 5′ extension, followed by ligation into Kpn2I/EcoRI-digested TORCAR2 backbone.

Subcellularly targeted versions of TORCAR2 were generated by excising HindIII/BamHI-digested fragments encoding the N-terminal 35 amino acids of Endothelial nitric oxide synthase (eNOS) (MGNLKSVAQEPGPPCGLGLGLGLGLCGKQGPATPA) from Golgi-ExRai-AktAR2, full-length LAMP1 from Lyso-ExRai-AMPKAR, and the N-terminal 30-amino acid leader sequence from DAKAP1 (MAIQLRSLFPLALPGMALLGWWWFFSRKK) from Mito-ExRai-AMPKAR, followed by ligation into HindIII/BamHI-digested TORCAR2 backbone to obtain Golgi-TORCAR2, Lyso-TORCAR2 and Mito-TORCAR2, respectively. Nuc-TORCAR2 was generated by appending three tandem repeats of an NLS (PKKKRKVEDA) to the N terminus of TORCAR2 by Gibson assembly using the NEBuilder HiFi DNA Assembly Kit (New England Biolabs). Targeted S/A mutants were constructed identically, using the corresponding TORCAR2 S/A construct as the backbone in place of wild-type TORCAR2. All plasmids were verified by Sanger or whole-plasmid sequencing (Azenta).

### Cell culture, transfection and starvation

NIH3T3 cells (CRL-1658, American Type Culture Collection (ATCC)) were cultured in DMEM (11885, Gibco) supplemented with 10% calf serum (30-2030, ATCC) and 1% penicillin–streptomycin (Sigma-Aldrich). Cells were routinely tested for Mycoplasma contamination and found negative. For transfection, cells were transfected with PolyJet transfection reagent (SL100688, SignaGen Laboratories) according to the manufacturer’s instructions and incubated in serum-free DMEM overnight (serum starvation). The next day, cells were incubated for 2 h in modified Hank’s balanced salt solution (1× HBSS, diluted from 10× HBSS; 14065, Gibco) supplemented with 20 mM HEPES, pH 7.4, and 2 g L^−1^ glucose at 37 °C (referred to as ‘double starvation’) before live-cell imaging. For Leu-O-Me treatment, cells were transfected, double-starved and stimulated with 7.5 mM Leu-O-Me.

### Lentivirus production and stable cell line generation for Raptor knock-down

For the generation of stable cell lines expressing TerminaTOR or control constructs, lentivirus was packaged in HEK293T cells. Specifically, HEK293T cells were cotransfected with the lentiviral transfer plasmid containing shRaptor^42^ + psPAX2 + pMD2.G using PolyJet. After 48 h, the supernatant was collected, filtered with a 0.45-μm syringe filter and added to NIH3T3 cells in 35-mm glass-bottom dishes. Polybrene transfection reagent (TR-1003-G, Millipore) was supplemented to improve the transduction. After 48 h, cells were passed in fresh growth medium containing puromycin (2 μg ml−1) to select transduced cells for at least 1 week. Cells were maintained in selection medium and passed for related experiments. Cells were then maintained in growth medium containing puromycin (2 μg ml−1) passaged for related experiments. Raptor-knockdown cell lines were generated as previously reported.

### Immunoblotting

Cells were washed with ice-cold PBS and then lysed directly in 3x SDS sample buffer. Equal amounts of total protein were separated by 4–15% SDS–PAGE and transferred to PVDF membranes. The membranes were blocked with TBS containing 0.1% Tween-20 and 5% BSA and then incubated overnight with primary antibodies overnight at 4 °C. The next day, membranes were washed, incubated with the appropriate horseradish peroxidase (HRP)-conjugated secondary antibodies and developed using HRP-based chemiluminescent substrate (34579 and 34076, Thermo Fisher Scientific). The following primary antibodies were used at 1:1000 dilution (Cell Signaling Technology): anti-pS6K1 (T389) (9205, rabbit polyclonal), anti-S6K1 (9202, rabbit polyclonal), anti-ULK1 (8054, rabbit monoclonal), anti-pULK1 (S757) (6888, rabbit polyclonal), anti-beta-Actin (8H10D10, mouse monoclonal). The primary antibody for Raptor was used at 1:2000 (proteintech 20984-1-AP, rabbit polyclonal). HRP-labeled goat anti-rabbit (PI31460) or anti-mouse (PI31430) secondary antibodies were purchased from Pierce and used at 1:10,000 dilution.

### Live-cell epifluorescence imaging

For live-cell imaging, cells were plated onto sterile glass-bottom 35-mm dishes (D35-14-1.5-N, CellVis) and grown to 60% confluency at 37 °C with 5% CO_2_. Double-starved or non-starved cells expressing biosensors were washed once with HBSS and imaged in the dark at room temperature. Images were acquired on a Zeiss Axio Observer Z1 microscope equipped with a 40X/1.3NA oil immersion objective (Carl Zeiss), Prime95B scientific complementary metal–oxide–semiconductor camera (Photometrics) and a motorized stage (Carl Zeiss) controlled by the MATScope imaging suite (GitHub: https://github.com/jinzhanglab-ucsd/MatScopeSuite). CFP images were acquired using an ET420/20x excitation filter, T4551pxt dichroic mirror, and AT470/40m emission filter. YFP images were acquired using an ET495/10x excitation filter, T5151p dichroic mirror, and ET535/25m emission filter. C/Y FRET images were acquired using an ET420/20x excitation filter, T4551pxt dichroic mirror, and ET535/25m emission filter. mCherry imaging was performed using an HQ568/55x excitation filter, Q600LPxr dichroic mirror, and HQ653/95m emission filter. EGFP was imaged using an ET480/30x excitation filter, T505dcxr dichroic, and ET535/50m emission filter. Exposure times were 50–500 ms and images were taken every 1 min. Imaging data were analyzed using custom MATLAB scripts. Briefly, fluorescence images were background-corrected, and regions of interest (ROIs) were manually selected. The C/Y FRET emission ratio R was calculated for each ROI on each frame of the image series. The ratio was normalized to the time point before the addition of PDGF/LeuOMe (t = 5 min), noted as R_0_. Time courses are plotted as the normalized ratio R/R_0_, and maximum responses as the largest ΔR/R_0_ ratio change after 40 min of stimulation for PDGF, and 25min for LeuOMe.

### Biosensor localization

NIH3T3 cells expressing Nuc-TORCAR2 were stained with SYTO™ 59 Red Fluorescent Nucleic Acid Stain (Invitrogen) at 5 µM in HBSS for 30 min. NIH3T3 cells expressing Mito-TORCAR2 stained with MitoTracker RED (Invitrogen) at 1 mM in HBSS for 30 min. NIH3T3 cells expressing Lyso-TORCAR2 stained with Lyso Tracker RED (Invitrogen) at 1 mM in HBSS for 30min. NIH3T3 cells expressing Golgi-TORCAR2 were co-transfected with TGN38-mCherry. Cells were then imaged on a Nikon Ti2-E motorized inverted microscope equipped with a 40x/1.3 NA oil objective (Nikon) and Perfect Focus system, an ORCA-Flash4.0 V3 sCMOS camera (Hamamatsu) and a SOLA white LED, and controlled by NIS-Elements Software (Version 5.42.06, Nikon Imaging). LysoTracker RED, MitoTracker RED and mCherry were acquired using a 535/50 excitation filter, 568LP dichroic mirror, and 645/75 emission filter at 200-ms exposure. YPet in TORCAR2 was excited at 488 nm and collected with a 505–550 nm band-pass filter. SYTO™ 59 was excited at 610 nm and collected with a 655–690 nm band-pass filter. Pearson’s coefficients for Golgi-TORCAR2, Lyso-TORCAR2 and Mito-TORCAR2 were calculated using Coloc 2 mode in ImageJ.

### Structure prediction and analysis

Structural models of the mTOR–substrate complex were generated with AlphaFold 3 (Abramson et al., 2024) through the AlphaFold Server (alphafoldserver.com; accessed November 2026). The input consisted of human mTOR residues 766–2549 (UniProt P42345), a 20-residue hybrid substrate peptide (VFAVGSPPAGSVLESVKEKF), and one molecule of ATP. The mTOR construct was N-terminally truncated to correspond to the mTORΔN construct used in previous crystallographic studies (Yang et al., 2013). In the substrate peptide, residues 11–20 correspond to S6K1 residues 394–403, the FRB-binding region identified by Yang et al. (2017), and Ser6 is the phosphoacceptor. Complexes of the hybrid substrate peptide with the Pin1 WW domain were similarly predicted with AlphaFold 3. Each prediction included human Pin1 residues 1–54 (UniProt Q13526), which comprise the WW domain (residues ∼6–39), and the 20-residue hybrid substrate peptide (VFAVGSPPAGSVLESVKEKF), in which Ser6 corresponds to Ser758 of ULK1. A total of 5 models were generated for each complex, and the top-ranked model was used for analysis. Per-residue confidence was assessed by predicted local distance difference test (pLDDT) scores. mTOR residues were renumbered to match UniProt numbering. Models were visualized and analyzed in UCSF ChimeraX version 1.9 (Meng et al., 2023).

### Statistics and reproducibility

All experiments were independently repeated as noted in the figure legends. All replication attempts were successful. Statistical analyses were performed using GraphPad Prism 10 (GraphPad Software). For Gaussian data, pairwise comparisons were performed using Student’s t-test or Welch’s unequal variance t-test, and comparisons among three or more groups were performed using ordinary one-way or two-way analysis of variance (ANOVA) followed by multiple comparisons tests as indicated in the figure legends. Non-Gaussian data were analyzed using the Mann-Whitney U test or Wilcoxon matched-pairs signed rank test for pairwise comparisons or the Kruskal-Wallis test followed by Dunn’s multiple comparisons test for analyses of three or more groups. Statistical significance was set at P < 0.05. Unless otherwise noted, averaged live-cell imaging time courses depict mean ± SEM.; box-and-whisker plots depict the mean and SEM, as indicated in the figure legends.

## Data availability

Plasmids generated in this study will be made available through Addgene (www.addgene.org/Jin_Zhang). Source data are provided with the manuscript.

## Acknowledgements

The authors thank Yanghao Zhong (Caltech) and Ayse Sahan (University of Chicago) for helpful insights, as well as the Zhang lab for constructive discussions. Q.Z. was supported in part by the UCSD Graduate Training Program in Cellular and Molecular Pharmacology through an institutional training grant from the National Institute of General Medical Sciences, T32 GM007752. E.Y.W. was supported by the UC San Diego Molecular Biophysics Training Grant from the National Institute of General Medical Sciences (T32 GM139795) and by an NIH fellowship from the National Heart, Lung, and Blood Institute (F31HL182106). This work was supported by NIH grants R01GM102362 to (D.W.), and R35 CA197622 and R01 DE030497 (to J.Z.).

## Author contributions

Q.Z. and J.Z. conceptualized the project. Q.Z. and V.P. cloned the sensor variants. Q.Z., V.P. and Z.S. performed the live-cell imaging experiments. Q.Z. and Z.S. performed the immunoblotting. E.Y.W. performed the colocalization experiments and generated the manuscript figures. Q.L. assisted Q.Z. with AlphaFold modeling. Q.Z. analyzed the presented data. Q.Z., S.M. and J.Z. wrote the manuscript with input from all authors. J.Z. supervised the study and coordinated the experiments.

## References

1. Saxton, R. A. & Sabatini, D. M. mTOR Signaling in Growth, Metabolism, and Disease. Cell 169, 361–371 (2017).

2. Liu, G. Y. & Sabatini, D. M. mTOR at the nexus of nutrition, growth, ageing and disease. Nat Rev Mol Cell Biol 21, 183–203 (2020).

3. Aylett, C. H. S. et al. Architecture of human mTOR complex 1. Science 351, 48–52 (2016).

4. Hara, K. et al. Raptor, a binding partner of target of rapamycin (TOR), mediates TOR action. Cell 110, 177–189 (2002).

5. Inoki, K., Li, Y., Zhu, T., Wu, J. & Guan, K.-L. TSC2 is phosphorylated and inhibited by Akt and suppresses mTOR signalling. Nat Cell Biol 4, 648–657 (2002).

6. Inoki, K., Li, Y., Xu, T. & Guan, K.-L. Rheb GTPase is a direct target of TSC2 GAP activity and regulates mTOR signaling. Genes Dev 17, 1829–1834 (2003).

7. Long, X., Lin, Y., Ortiz-Vega, S., Yonezawa, K. & Avruch, J. Rheb binds and regulates the mTOR kinase. Curr Biol 15, 702–713 (2005).

8. Sekiguchi, T., Hirose, E., Nakashima, N., Ii, M. & Nishimoto, T. Novel G proteins, Rag C and Rag D, interact with GTP-binding proteins, Rag A and Rag B. J Biol Chem 276, 7246–7257 (2001).

9. Sancak, Y. et al. The Rag GTPases Bind Raptor and Mediate Amino Acid Signaling to mTORC1. Science 320, 1496–1501 (2008).

10. Sancak, Y. et al. Ragulator-Rag Complex Targets mTORC1 to the Lysosomal Surface and Is Necessary for Its Activation by Amino Acids. Cell 141, 290–303 (2010).

11. Settembre, C., Fraldi, A., Medina, D. L. & Ballabio, A. Signals from the lysosome: a control centre for cellular clearance and energy metabolism. Nat Rev Mol Cell Biol 14, 283–296 (2013).

12. Kim, J. E. & Chen, J. Cytoplasmic-nuclear shuttling of FKBP12-rapamycin-associated protein is involved in rapamycin-sensitive signaling and translation initiation. Proc Natl Acad Sci U S A 97, 14340–14345 (2000).

13. Drenan, R. M., Liu, X., Bertram, P. G. & Zheng, X. F. S. FKBP12-Rapamycin-associated Protein or Mammalian Target of Rapamycin (FRAP/mTOR) Localization in the Endoplasmic Reticulum and the Golgi Apparatus *. Journal of Biological Chemistry 279, 772–778 (2004).

14. Desai, B. N., Myers, B. R. & Schreiber, S. L. FKBP12-rapamycin-associated protein associates with mitochondria and senses osmotic stress via mitochondrial dysfunction. Proc Natl Acad Sci U S A 99, 4319–4324 (2002).

15. Zhang, J. et al. A tuberous sclerosis complex signalling node at the peroxisome regulates mTORC1 and autophagy in response to ROS. Nat Cell Biol 15, 1186–1196 (2013).

16. Zhang, J., Ma, Y., Taylor, S. S. & Tsien, R. Y. Genetically encoded reporters of protein kinase A activity reveal impact of substrate tethering. Proceedings of the National Academy of Sciences 98, 14997–15002 (2001).

17. Gest, A. M. M. et al. Molecular Spies in Action: Genetically Encoded Fluorescent Biosensors Light up Cellular Signals. Chem Rev 124, 12573–12660 (2024).

18. Greenwald, E. C., Mehta, S. & Zhang, J. Genetically Encoded Fluorescent Biosensors Illuminate the Spatiotemporal Regulation of Signaling Networks. Chem Rev 118, 11707–11794 (2018).

19. Zhou, X. et al. Dynamic Visualization of mTORC1 Activity in Living Cells. Cell Reports 10, 1767–1777 (2015).

20. Makhoul, C., Houghton, F. J., Hinde, E. & Gleeson, P. A. Arf5-mediated regulation of mTORC1 at the plasma membrane. Mol Biol Cell 34, ar23 (2023).

21. Zhou, X. et al. Location-specific inhibition of Akt reveals regulation of mTORC1 activity in the nucleus. Nat Commun 11, 6088 (2020).

22. Zhong, Y., Zhou, X., Guan, K.-L. & Zhang, J. Rheb regulates nuclear mTORC1 activity independent of farnesylation. Cell Chemical Biology 29, 1037–1045.e4 (2022).

23. Zhong, Y. et al. Genetically targeted mTORC1 inhibitor reveals transcriptional control by nuclear mTORC1. Nat Chem Biol 1–12 (2026) doi:10.1038/s41589-026-02188-z.

24. Böhm, R. et al. The dynamic mechanism of 4E-BP1 recognition and phosphorylation by mTORC1. Molecular Cell 81, 2403–2416.e5 (2021).

25. Kim, J., Kundu, M., Viollet, B. & Guan, K.-L. AMPK and mTOR regulate autophagy through direct phosphorylation of Ulk1. Nat Cell Biol 13, 132–141 (2011).

26. Hosokawa, N. et al. Nutrient-dependent mTORC1 Association with the ULK1–Atg13– FIP200 Complex Required for Autophagy. Molecular Biology of the Cell 20, 1981 (2009).

27. Hsu, P. P. et al. The mTOR-regulated phosphoproteome reveals a mechanism of mTORC1-mediated inhibition of growth factor signaling. Science 332, 1317–1322 (2011).

28. Kang, S. A. et al. mTORC1 Phosphorylation Sites Encode Their Sensitivity to Starvation and Rapamycin. Science 341, 1236566 (2013).

29. Keyes, J. et al. Signaling diversity enabled by Rap1-regulated plasma membrane ERK with distinct temporal dynamics. eLife 9, e57410 (2020).

30. Yang, H. et al. Mechanisms of mTORC1 activation by RHEB and inhibition by PRAS40. Nature 552, 368–373 (2017).

31. Zhang, J.-F. et al. Sensitive and Selective Next-Generation FRET-based PKA Biosensors. Preprint at 10.64898/2026.02.06.702976 (2026).

32. Komatsu, N. et al. Development of an optimized backbone of FRET biosensors for kinases and GTPases. Mol Biol Cell 22, 4647–4656 (2011).

33. Deuschle, K. et al. Construction and optimization of a family of genetically encoded metabolite sensors by semirational protein engineering. Protein Science 14, 2304–2314 (2005).

34. Hires, S. A., Zhu, Y. & Tsien, R. Y. Optical measurement of synaptic glutamate spillover and reuptake by linker optimized glutamate-sensitive fluorescent reporters. Proc Natl Acad Sci U S A 105, 4411–4416 (2008).

35. Schalm, S. S. & Blenis, J. Identification of a conserved motif required for mTOR signaling. Curr Biol 12, 632–639 (2002).

36. Thoreen, C. C. et al. An ATP-competitive mammalian target of rapamycin inhibitor reveals rapamycin-resistant functions of mTORC1. J Biol Chem 284, 8023–8032 (2009).

37. Choi, J., Chen, J., Schreiber, S. L. & Clardy, J. Structure of the FKBP12-rapamycin complex interacting with the binding domain of human FRAP. Science 273, 239–242 (1996).

38. Sarbassov, D. D. et al. Rictor, a novel binding partner of mTOR, defines a rapamycin-insensitive and raptor-independent pathway that regulates the cytoskeleton. Curr Biol 14, 1296– 1302 (2004).

39. Guertin, D. A. et al. Ablation in mice of the mTORC components raptor, rictor, or mLST8 reveals that mTORC2 is required for signaling to Akt-FOXO and PKCalpha, but not S6K1. Dev Cell 11, 859–871 (2006).

40. Kim, D.-H. et al. mTOR Interacts with Raptor to Form a Nutrient-Sensitive Complex that Signals to the Cell Growth Machinery. Cell 110, 163–175 (2002).

41. Jacinto, E. et al. Mammalian TOR complex 2 controls the actin cytoskeleton and is rapamycin insensitive. Nat Cell Biol 6, 1122–1128 (2004).

42. Thoreen, C. C. et al. An ATP-competitive mammalian target of rapamycin inhibitor reveals rapamycin-resistant functions of mTORC1. J Biol Chem 284, 8023–8032 (2009).

43. Menon, S. et al. Spatial control of the TSC complex integrates insulin and nutrient regulation of mTORC1 at the lysosome. Cell 156, 771–785 (2014).

44. Ramanathan, A. & Schreiber, S. L. Direct control of mitochondrial function by mTOR. Proc Natl Acad Sci U S A 106, 22229–22232 (2009).

45. Kalderon, D., Roberts, B. L., Richardson, W. D. & Smith, A. E. A short amino acid sequence able to specify nuclear location. Cell 39, 499–509 (1984).

46. Ma, Y. & Taylor, S. A 15-residue bifunctional element in D-AKAP1 is required for both endoplasmic reticulum and mitochondrial targeting. J Biol Chem 277, 27328–27336 (2002).

47. Mayinger, P. Signaling at the Golgi. Cold Spring Harb Perspect Biol 3, a005314 (2011).

48. Makowski, S. L., Tran, T. T. & Field, S. J. Emerging themes of regulation at the Golgi. Curr Opin Cell Biol 45, 17–23 (2017).

49. Makhoul, C. & Gleeson, P. A. Regulation of mTORC1 activity by the Golgi apparatus. Fac Rev 10, 50 (2021).

50. Liu, X. & Zheng, X. F. S. Endoplasmic Reticulum and Golgi Localization Sequences for Mammalian Target of Rapamycin. MBoC 18, 1073–1082 (2007).

51. Nüchel, J. et al. An mTORC1-GRASP55 signaling axis controls unconventional secretion to reshape the extracellular proteome upon stress. Molecular Cell 81, 3275–3293.e12 (2021).

52. Kaeser-Pebernard, S. et al. mTORC1 controls Golgi architecture and vesicle secretion by phosphorylation of SCYL1. Nat Commun 13, 4685 (2022).

53. Hao, F. et al. Rheb localized on the Golgi membrane activates lysosome-localized mTORC1 at the Golgi-lysosome contact site. J Cell Sci 131, jcs208017 (2018).

54. Liu, J., Hughes, T. E. & Sessa, W. C. The first 35 amino acids and fatty acylation sites determine the molecular targeting of endothelial nitric oxide synthase into the Golgi region of cells: a green fluorescent protein study. J Cell Biol 137, 1525–1535 (1997).

55. Fan, S.-J. et al. PAT4 levels control amino-acid sensitivity of rapamycin-resistant mTORC1 from the Golgi and affect clinical outcome in colorectal cancer. Oncogene 35, 3004– 3015 (2016).

