## Supplementary Figures 1 and 2 for "Redesigned TORC1 fluorescent biosensor uncovers Golgi activity"

### Supplement

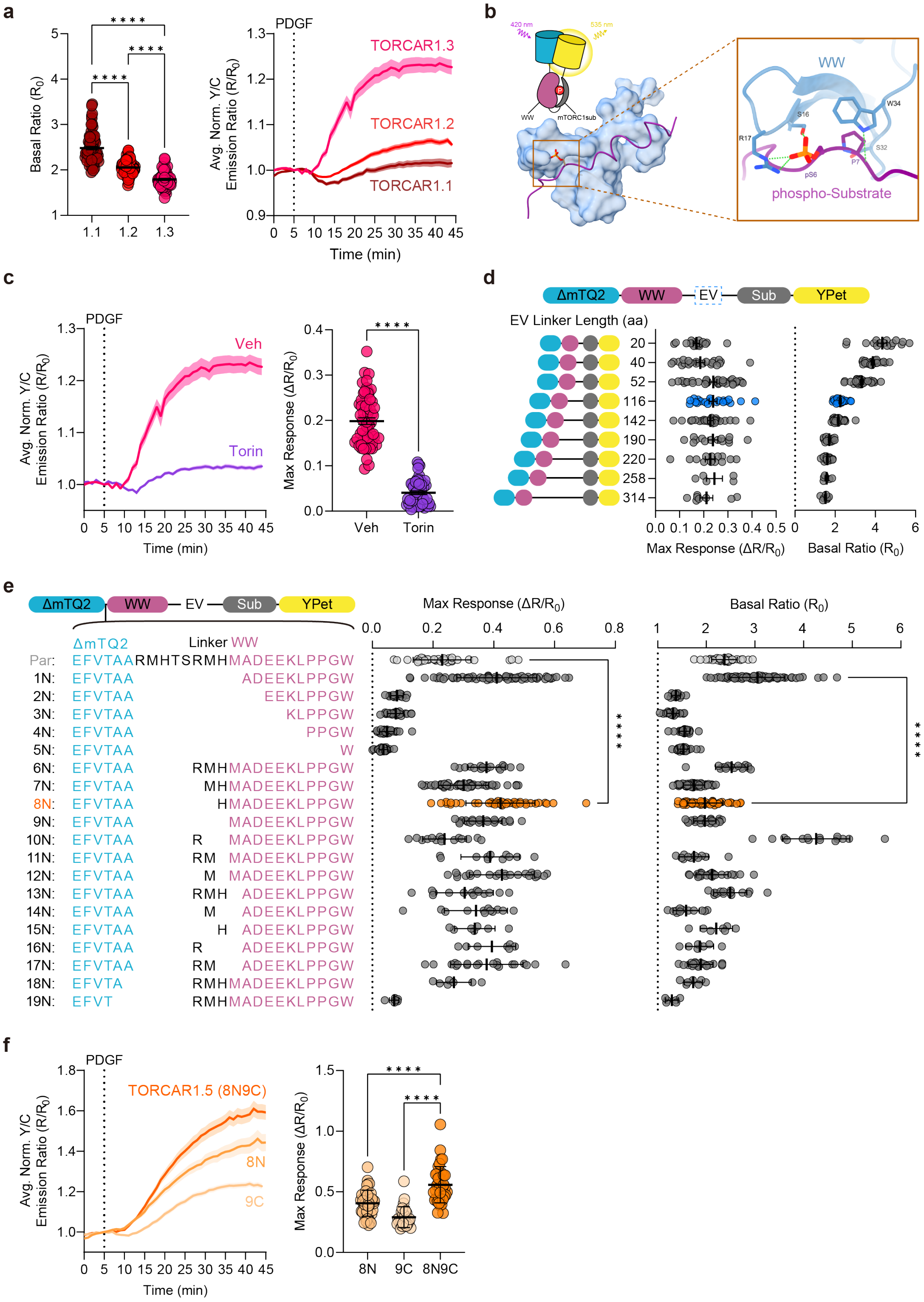


a
Basal Ratio ($R_0$)
5
4
3
2
1
1.1
1.2
1.3
****
****
****
PDGF
Avg. Norm. Y/C Emission Ratio ($R/R_0$)
1.3
1.2
1.1
1.0
0.9
TORCAR1.3
TORCAR1.2
TORCAR1.1
0 5 10 15 20 25 30 35 40 45
Time (min)
b
420 nm
535 nm
P
WW
mTORC1sub
WW
S16
W34
R17
S32
P7
pS6
phospho-Substrate
c
PDGF
Avg. Norm. Y/C Emission Ratio ($R/R_0$)
1.3
1.2
1.1
1.0
Veh
Torin
0 5 10 15 20 25 30 35 40 45
Time (min)
Max Response ($\Delta R/R_0$)
0.4
0.3
0.2
0.1
0.0
****
Veh
Torin
d
ΔmTQ2
WW
EV
Sub
YPet
EV Linker Length (aa)
20
40
52
116
142
190
220
258
314
0.0 0.1 0.2 0.3 0.4 0.5
Max Response ($\Delta R/R_0$)
0 2 4 6
Basal Ratio ($R_0$)
e
ΔmTQ2
WW
EV
Sub
YPet
Max Response ($\Delta R/R_0$)
0.0 0.2 0.4 0.6 0.8
Basal Ratio ($R_0$)
1 2 3 4 5 6
ΔmTQ2 Linker WW
Par: EFVTAA RMHTSRMH MADEEKLPPGW
1N: EFVTAA ADEEKLPPGW
2N: EFVTAA EEKLPPGW
3N: EFVTAA KLPPGW
4N: EFVTAA PPGW
5N: EFVTAA W
6N: EFVTAA RMH MADEEKLPPGW
7N: EFVTAA MH MADEEKLPPGW
8N: EFVTAA H MADEEKLPPGW
9N: EFVTAA MADEEKLPPGW
10N: EFVTAA R MADEEKLPPGW
11N: EFVTAA RM MADEEKLPPGW
12N: EFVTAA M MADEEKLPPGW
13N: EFVTAA RMH ADEEKLPPGW
14N: EFVTAA M ADEEKLPPGW
15N: EFVTAA H ADEEKLPPGW
16N: EFVTAA R ADEEKLPPGW
17N: EFVTAA RM ADEEKLPPGW
18N: EFVTA RMH MADEEKLPPGW
19N: EFVT RMH MADEEKLPPGW
****
****
f
PDGF
Avg. Norm. Y/C Emission Ratio ($R/R_0$)
1.8
1.6
1.4
1.2
1.0
TORCAR1.5 (8N9C)
8N
9C
0 5 10 15 20 25 30 35 40 45
Time (min)
Max Response ($\Delta R/R_0$)
1.5
1.0
0.5
0.0
****
****
8N
9C
8N9C

### Supplementary Figure 1. Rational engineering of a mTORC1 sensor with enhanced sensitivity, related to Figure 1.

**a.** Representative time course of NIH3T3 cells expressing TORCAR 1.1, 1.2, or 1.3 in response to PDGF (50 ng/mL). **b.** Engineered substrate binding to the WW domain. Schematic of the sensor in the phosphorylated state (left), and Alpha Fold modeling of engineered substrate binding to the WW domain (right). **c.** Representative time course (left) and maximum response (right) of TORCAR 1.3 response to PDGF in cells pretreated with Torin 1 (1 μM) or vehicle (veh) for 1h. **d.** Optimization of the EV linker. Top, schematic of TORCAR2 indicating the EV linker between the substrate and the WW domain. Bottom, maximum response ($\Delta R/R_0$) to PDGF (50 ng/mL) (left) and basal emission ratio (right) for each linker variant; each symbol represents one cell (n = 83-5 cells per variant) **e.** Full panel of variants testes for junction optimization mTurquoise2Δ and the WW domain Left, schematic highlighting the modified junctions, which specific variants detailed below. Right, maximum response (left) to PDGF (50 ng/mL) and basal emission ratio (right) in double-starved NIH3T3 cells (n = 83–18 cells; ≥ 3 independent experiments per variant)**. f.** Representative time course (left) of TORCAR 1.4 linker variants 8N (n = 9 cells), 8C (n=9 cells), and 8N8C (n = 16 cells) and maximum response (right) of 8N (n = 20), 8C (n = 23), and 8N8C (n = 55) in PDGF-treated NIH3T3 cells. Time courses are representative of 3 independent experiments unless specified. Data are mean ± SEM from three independent experiments. Dashed lines indicate compound additions. Data were analyzed using multiple unpaired, two-sided Student's t-tests (**c-f**). ns, $P > 0.05$; *$P \leq 0.05$; **$P \leq 0.01$; ***$P \leq 0.001$; **$P \leq 0.0001$.

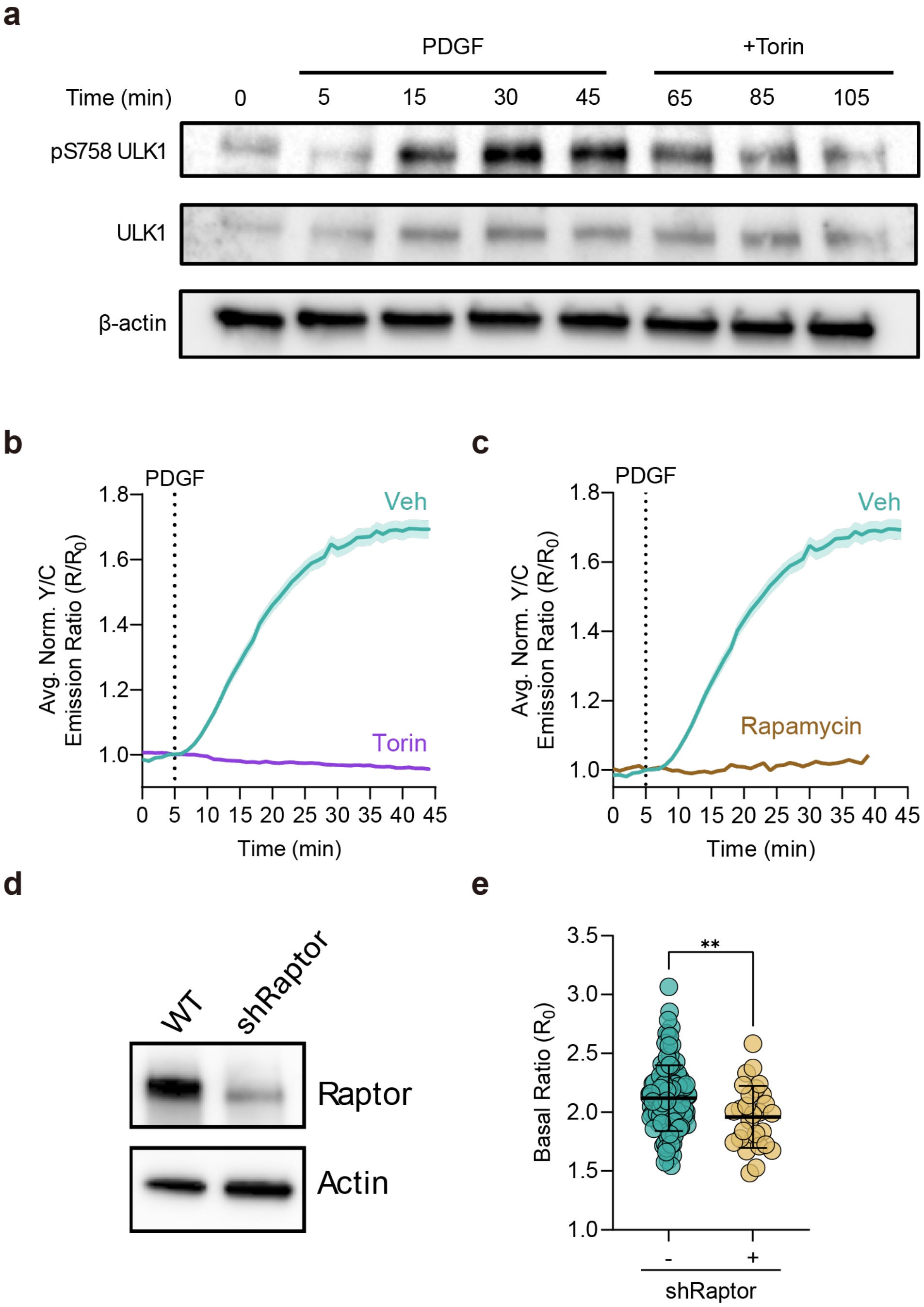


**Supplementary Figure 2: Characterization of TORCAR2 performance and specificity, related to Figure 2.**

**a.** Representative western blot images from **Fig. 2a**. Cells were lysed at the indicated timepoints, and pULK1(S758), ULK1, pS6K1(S389), S6K1, as well as beta-Actin (loading control) were quantified using SDS-PAGE/Western blot. **b-c.** Representative time courses of PDGF (50ng/ml) induced TORCAR2 ($n = 29$ cells) response in double starved NIH3T3 cells pretreated with Torin 1 (**b**; 1 μM, $n = 7$ cells)) or Rapamycin (**c**; 1 μM, $n = 17$ cells) for 1h. **d.** Representative western blot image of WT and shRaptor NIH3T3 cells. Cells were lysed at the indicated timepoints, and Raptor and Actin (loading control) were analyzed using SDS-PAGE/Western blot. **e.** Basal CY_FRET/CFP emission ratio of TORCAR2 in double starved WT ($n = 112$ cells) or shRaptor ($n = 28$ cells) NIH3T3 cells. Time courses are representative of 3 independent experiments; maximum response is pooled from 3 independent experiments. Data are mean ± SEM from three independent experiments. Dashed lines indicate compound additions. Data were analyzed using multiple unpaired, two-sided Student's t-tests (**e**). Significance symbols denote ns, $P > 0.05$; *$P \leq 0.05$; **$P \leq 0.01$; ***$P \leq 0.001$; **$P \leq 0.0001$.
